# Spatial and temporal brain dynamics for stroke patient stratification

**DOI:** 10.64898/2026.12.25.776810

**Authors:** Qing Liu, Shuoyang Liu, Jianhua Zhang, Xiangyang Lin, Leonardo Lyra Gollo, Yan Zhang, Wenyi Li, Weiming Liu, Haitao Lu, Yan Zhao, Ran Jiao, Jun Xu, Yunyun Zhang, Dongsheng Xu, Kaichao Wu

## Abstract

Clinical assessments of stroke-related disability may overlook heterogeneity in the underlying neural dynamics. Here, we develop a dual-axis framework that captures spatial and temporal features of brain activity using a common electroencephalographic measure derived from recurrence quantification analysis. In 50 stroke survivors and 50 healthy controls, interhemispheric asymmetry differed markedly between groups, whereas temporal reactivity showed substantial overlap. Among stroke survivors, the two features showed little linear correlation (*r* = −0.074) and distinct clinical associations. Spatial asymmetry differed across disability strata, whereas greater temporal reactivity was associated with greater independence in daily activities after adjustment for age and time since stroke. Unsupervised clustering identified two EEG-defined subgroups distinguished primarily by spatial asymmetry, without significant differences in baseline clinical severity. Together, these findings support a multidimensional view of post-stroke neural heterogeneity and provide a quantitative framework for integrating neurophysiological features into clinical stratification.

## Introduction

Stroke is a leading cause of long-term disability in adults worldwide ^1^. Focal brain injury disrupts white matter pathways and affects distant regions, extending lesion effects across distributed brain networks ^2, 3, 4, 5^. Recovery involves processes at several scales, including restoration of function in spared circuits ^6^, perilesional cortical remapping, and large-scale network reorganization ^2, 3, 7, 8^. Functional imaging has linked acute disturbances in network organization to concurrent neurological deficits ^9, 10^ and longitudinal changes in functional connectivity to motor improvement ^11, 12^. How focal injury alters network activity, and how these alterations relate to inter-individual differences in function, is therefore central to explaining variability in stroke recovery. What remains unclear is whether these network-level alterations share a common macroscopic electrophysiological signature in scalp electroencephalography (EEG).

Evidence from microscopic and mesoscopic models and from functional imaging indicates that stroke alters both the temporal dynamics of neural activity and coordination across brain regions ^13, 14, 15, 16, 17, 18, 19^.

Simulations of interacting neurons suggest that increased neuronal excitability can prolong intrinsic network timescales ^13^. Mesoscopic models link post-stroke slow activity to thalamocortical dysfunction and reduced local excitatory input ^14, 15^, and suggest that lesion-induced structural disconnection can limit the propagation of neural activity ^16^. Resting-state functional imaging likewise shows prolonged intrinsic timescales in several cortical regions ^13^ and indicates that patients with moderate-to-severe subcortical stroke spend more time in a state characterized by functional segregation between the left and right dorsal premotor cortices ^17^. Collectively, these findings point to two dimensions of post-stroke network activity: temporal slowing and spatial imbalance. Yet these dimensions are typically reported within separate frameworks, and no scalp EEG metric has characterized both within a common physical framework.

These findings raise the question of how temporal dynamics and interhemispheric coordination manifest during motor tasks. Early after stroke, cortical stimulation can evoke slow oscillations, providing electrophysiological evidence of slowing in evoked cortical responses ^20, 21^. Resting EEG also reveals patterns of hemispheric asymmetry associated with lesion location ^22^, and the lateralization of event-related synchronization during affected-hand motor imagery correlates with spasticity scores ^23^, suggesting that imbalance across bilateral sensorimotor regions may be functionally meaningful ^24^. Reproducible patterns of EEG activity have also been identified during motor imagery ^25, 26^. Task-based EEG therefore allows examination of how activity changes from preparation to imagery, how it is distributed across hemispheres during the task, and how these features relate to clinical function ^27, 28^. Most studies, however, have treated temporal slowing and spatial imbalance separately; whether they are separable, approximately orthogonal dimensions with distinct clinical relevance remains untested within a single task paradigm.

A common physical framework is therefore needed to characterize both dimensions at the level of scalp EEG. We therefore propose a dual-axis phase-space dynamics framework based on laminarity (*LAM*), a measure derived from recurrence quantification analysis (RQA) ^29^, to capture both dimensions. *LAM* quantifies the tendency of phase-space trajectories to remain within local neighborhoods, allowing a single statistic to reflect both system slowing and changes in coordination structure without combining two incommensurable metrics. The temporal axis, task-related reactivity of laminarity (*TR_LAM_*), quantifies the percentage change in *LAM* from preparation to motor imagery. The spatial axis, absolute laterality index of laminarity (|*LI_LAM_*|), quantifies the absolute difference in task-state *LAM* between the left and right sensorimotor channels, normalized by their sum. Together, these measures provide a way to test for macroscopic electrophysiological signatures of post-stroke network collapse. We reasoned that a valid framework would yield *TR_LAM_* and |*LI_LAM_*| that (i) vary acceptably in healthy references, (ii) deviate in patients with stroke in relation to clinical function, and (iii) are approximately orthogonal, indicating that the two axes capture distinct aspects of network collapse.

Using this framework, we characterized both EEG features in patients with acute ischemic stroke, with healthy participants as a reference. We tested whether the axes were approximately orthogonal and examined how each mapped onto clinical function. We then used unsupervised clustering to identify potential patient subtypes and assessed their stability within the study sample. Finally, in an exploratory cohort of seven patients, we compared within-patient responses along both axes during fingertip vibration, active finger flexion, and their combination. This comparison provides a basis for future studies examining how individual responses to sensory and motor tasks relate to tolerance of rehabilitation interventions.

## Results

### Spatial and temporal features of the dual-axis *LAM* framework

To characterize the temporal and spatial manifestations of the proposed framework, we compared representative task-state recurrence plots and participant-level features between stroke and healthy cohorts. The illustrative stroke recording contained extended recurrent structures and locally dense regions, whereas the healthy example showed a more dispersed texture (Fig. 1a). Across 50 participants per group, *TR_LAM_* showed substantial distributional overlap, with no statistically significant group difference (*P* = 0.102). |*LI_LAM_*| differed more clearly between the groups (*P* = 3.31×10⁻ ¹⁰; Fig. 1b,c), identifying spatial imbalance as the more pronounced cohort-level contrast.

**Fig. 1.**
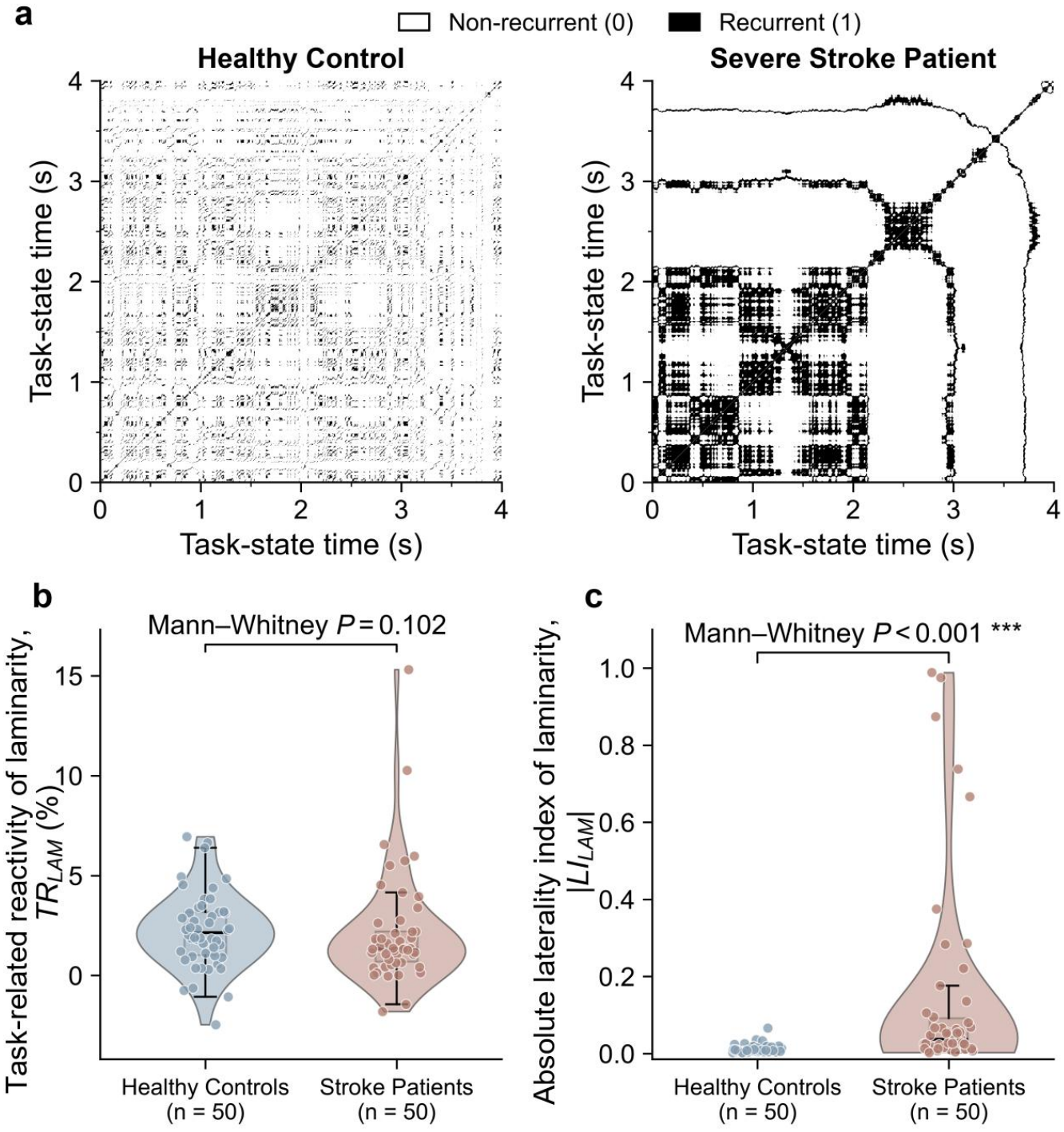
Spatiotemporal neurodynamic operators distinctly characterize the pathological constraints in stroke. **a**, Representative recurrence plots (RP) contrasting the task-state neural dynamics of a healthy control (left) and a severe stroke patient (right). In the stroke example, dense patches mark time intervals in which similar EEG states recur frequently. Vertical runs indicate that successive states remain close to a given reference state and contribute to *LAM*. **b**, Comparison of *TR_LAM_* between healthy controls (*n* = 50) and stroke patients (*n* = 50). The between-cohort comparison of *TR_LAM_* yielded *U* = 1488, *P* = 0.102 (two-sided Mann-Whitney *U* test; rank-biserial correlation *r_rb_* = 0.190), without a statistically significant difference in temporal dynamic flexibility in this sample. **c**, Comparison of |*LI_LAM_*| between the two cohorts (*n* = 50 per group), highlighting severe spatial imbalance in the stroke group (*P* < 0.001 [3.31 × 10^−10^], two-sided Mann-Whitney *U* test; rank-biserial correlation *r_rb_* = −0.730). In **b** and **c**, data distributions are illustrated using violin plots with overlaid boxplots (showing the median, first and third quartiles, and 1.5 times interquartile range) and transparent individual scatter points. Each point in **b** and **c** summarizes 20 trials. The healthy density contour is omitted in **c**, with all observations and its boxplot retained. *P* values are asymptotic with tie and continuity corrections and are unadjusted for multiplicity.

Within-cohort receiver operating characteristic (ROC) analysis likewise gave the highest area under the curve (AUC) point estimate to absolute laterality (0.865; Supplementary Fig. 1). Its AUC decreased to 0.651 under the separate whole-scalp processing pipeline in the same 100 participants (paired difference −0.214, 95% confidence interval (CI) −0.299 to −0.132; Supplementary Fig. 2), indicating that the magnitude of the spatial contrast depended on the processing pipeline.

### Temporal and spatial neurodynamic axes are decoupled

Although traditional correlation analysis showed no significant linear relationship between the two features (Pearson *r* = −0.074, *P* = 0.607), we recognize that a non-significant *P*-value cannot formally confirm independence. Therefore, we applied two one-sided tests (TOST) for equivalence and Bayesian inference. While the TOST yielded inconclusive results for the strict ±0.2 bounds—likely constrained by the current sample size (*n* = 50)—the primary Bayesian analysis provided substantial evidence for the zero-correlation model (*BF*_01_ = 4.99). Locally Estimated Scatterplot Smoothing (LOESS) analyses further characterized local variations in the observed relationship and their sensitivity to smoothing span (Supplementary Figs. 3 and 4). These multi-level statistical evaluations support that temporal slowing and spatial imbalance act as relatively decoupled pathological axes.

### Spatial and temporal axes dissociate clinical correlates

We examined the clinical correlates mapping by relating the spatial and temporal features to baseline modified Rankin Scale (mRS) and modified Barthel Index (MBI) scores. Median |*LI_LAM_*| was 0.0628 in participants with mRS≤1 and 0.0268 in those with mRS>1, revealing a significant between-group difference (*P* = 0.0349; Cliff’s δ = 0.369; Fig. 3a). Notably, while the mRS ≤ 1 group had a higher median, the mRS > 1 group exhibited greater dispersion, including the highest observed values (maximum 0.9885 vs. 0.8740). This suggests that severe spatial imbalance may manifest in a subset of patients in the mRS > 1 group, creating a distributional shift rather than a simple uniform decrease.

Temporal reactivity correlated positively with MBI (*r* = 0.349, *P* = 0.0130; Fig. 3b). After adjustment for age and onset-to-enrolment days, each percentage-point increase in *TR_LAM_* was associated with a 2.47-point higher MBI score (95% CI 0.88–4.07; HC3 *P* = 0.00239; Fig. 3c). Together, these findings indicate that the spatial measure captures a distinct distributional contrast across mRS strata, whereas the temporal measure shows a continuous association with independence in daily activities.

To test the robustness of the temporal association, we performed several supplementary analyses. Its Spearman coefficient remained positive (*ρ* = 0.270, unadjusted *P* = 0.0577, BH *q* = 0.341), though none of the 20 feature–clinical tests reached the Benjamini-Hochberg (BH)-adjusted threshold (Supplementary Fig. 5). The direction of the association remained positive across alternative thresholds and embedding delays, although the τ = 2-sample setting did not reach nominal significance (*r* = 0.224, *P* = 0.117; Supplementary Figs. 6 and 7).

### Two distinct phenotypes drive spatial EEG heterogeneity

To stratify patients within the dual-axis framework, we applied K-means to standardized *TR_LAM_* and |*LI_LAM_*|. Among candidate solutions containing at least five participants per cluster, *K* = 2 had the highest mean silhouette coefficient (0.682), yielding C1 with five participants and C2 with 45. C1 occupied the high-absolute-laterality region, whereas C2 clustered at lower laterality across a broader range of temporal reactivity (Fig. 4a). Mean bootstrap Jaccard indices were 0.656 for C1 and 0.936 for C2, with a median of 1.000 in both clusters (Supplementary Fig. 3), indicating robust cluster stability despite the small sample size of C1.

Mean task-state *LAM* maps from the separate 26-channel whole-scalp processing branch revealed the group-level spatial distributions across 53 healthy and 50 stroke participants and their mean differences (Fig. 4b). The principal healthy topographic pattern was similar when restricted to the fixed 50-participant subset (Supplementary Fig. 8). Median MBI scores were 85 and 65 in C1 and C2, respectively, which did not differ significantly between clusters (permutation *U* test, unadjusted *P* = 0.118; Fig. 4c). Age, onset-to-enrolment days, National Institutes of Health Stroke Scale (NIHSS), and mRS also showed no significant between-cluster differences (Supplementary Table 1). Thus, the two-feature grouping primarily captured heterogeneity in spatial EEG characteristics rather than baseline clinical severity.

### Phenotypic deviations are predominantly spatial

To position the two phenotypes within the proposed state-space framework, we compared their centroids with the mean two-feature coordinates of 50 healthy participants (Fig. 5). Deviations were predominantly spatial. C1 had *TR_LAM_* lower by 1.09 percentage points and |*LI_LAM_*| higher by 0.837 than the healthy centroid; corresponding C2 offsets were +0.01 percentage points and +0.051. Thus, relative to the healthy reference, C1 exhibited a pronounced spatial displacement, whereas C2 remained closely aligned with the healthy low-laterality region in both spatial and temporal dimensions.

### Exploratory responses reveal individual variability

We extended the dual-axis description to condition-dependent responses in a separate exploratory cohort of seven stroke participants, comparing 40-Hz fingertip vibration, active finger flexion, and their combination (Supplementary Fig. 9). Mean *TR_LAM_* was highest during the combined condition, whereas mean |*LI_LAM_*| was highest during active flexion. Notably, individual trajectories along both axes varied substantially in direction and magnitude. Both features yielded non-significant main effects of condition (exact Friedman *P* = 0.486 and Kendall’s *W* = 0.143); all three paired contrasts within each feature had Holm-adjusted *P*≥0.656. Despite the lack of statistical significance at the group level, which is unsurprising given the small sample size, these observations demonstrate the feasibility of extending the framework from cross-sectional stratification to within-participant responses across distinct sensorimotor conditions.

## Discussion

In this study, we proposed and tested a dual-axis phase-space dynamics framework to capture the macroscopic electrophysiological expression of post-stroke network dysfunction. Using *LAM*, a recurrence-based measure sensitive to the tendency of phase-space trajectories to dwell in local neighborhoods, we derived two orthogonal metrics: *TR_LAM_*, indexing the temporal dimension of network slowing, and |*LI_LAM_* |, indexing the spatial dimension of interhemispheric imbalance. In a cohort of patients with acute ischemic stroke and healthy references, these axes behaved as approximately orthogonal and mapped onto distinct clinical profiles. Within the stroke cohort, the spatial axis related to overall disability and the temporal axis to independence in daily activities. Unsupervised clustering along these axes identified two EEG-defined stroke survivor subgroups (C1 and C2) supporting the view that post-stroke network dysfunction is not a unitary phenomenon-but a multidimensional process with dissociable temporal and spatial components. In this cohort, the separation between the two patient subgroups was clearest along the spatial axis.

The elevated |*LI_LAM_*| in the C1 subgroup may reflect an alteration in the balance of interhemispheric interactions. In the healthy brain, interhemispheric inhibition (IHI) serves to sharpen lateralized motor commands and prevent mirror movements ^30^. After unilateral injury, the contralesional motor cortex may exhibit reduced intracortical inhibition ^31^ and may exert excessive inhibition on the ipsilesional motor cortex ^32, 33^. The functional influence of contralesional motor regions may vary with the structural integrity of the ipsilesional motor network ^34, 35^. Although scalp EEG cannot directly verify structural disconnection, the spatial pattern we observed—a pronounced and task-persistent laterality shift—aligns with the physiological signature of this disinhibited contralesional drive. Importantly, this interpretation does not require the imbalance to be irreversible; rather, it may reflect a distinct state of functional reorganization whose adaptive or maladaptive significance remains to be established.. The possibility of further functional reorganization is consistent with clinical observations that while some patients plateau in a severely impaired state, they retain latent potential for targeted neuromodulation ^36, 37, 38^. In a trial of brain-actuated functional electrical stimulation for chronic stroke, improvements in upper-limb motor function correlated with increased EEG connectivity among motor regions in the ipsilesional hemisphere ^39^.

The temporal axis, indexed by *TR_LAM_*, may reflect differences in the flexibility with which sensorimotor circuits transition between functional states. Healthy sensorimotor cortex transitions rapidly between functional states during motor preparation and execution ^40^, a process supported by a dynamic excitation/inhibition (E/I) balance that enables task-related desynchronization ^41^. A greater tendency for the trajectory to remain within a local region of phase space, as captured by elevated *TR_LAM_*, suggests that this transition is slowed or incomplete. One plausible substrate is a shift in local E/I balance—for example, reduced phasic inhibition or excessive recurrent excitation—that biases the network toward a persistent oscillatory regime. This interpretation resonates with computational accounts linking increased neuronal excitability to prolonged intrinsic timescales ^13^ and with mesoscopic models that attribute post-stroke slow activity to altered thalamocortical and local excitatory drive ^14, 15^. Local cortical bistability may also underlie post-injury sleep-like slow waves and contribute to the disruption of functional network interactions ^42, 43^. Crucially, this measure does not imply that the network is silent or uniformly slow. It may instead reflect differences in the persistence of dynamical states, which could influence how flexibly the motor system responds to changing task demands.

The approximate orthogonality of *TR_LAM_* and |*LI_LAM_*| carries a substantive implication: temporal rigidity and spatial imbalance are not merely two descriptions of the same underlying severity gradient. If they were collinear, a single axis would suffice, and patient stratification would reduce to a unidimensional ranking. Instead, the dissociability of the two axes suggests that partially distinct pathophysiological processes— microcircuit-level E/I dynamics on one hand, and large-scale interhemispheric coupling on the other—can vary somewhat independently across individuals. The two subgroups we identified are consistent with this view: one subgroup maintained a relatively preserved balance along both axes, whereas the other exhibited an extreme displacement along the spatial axis despite showing overlapping temporal reactivity. This dissociation should not be read as proof of a shared cause; it may instead reflect a threshold phenomenon in which sufficiently severe disruption identifies a distinct pathological subtype, or a common upstream factor that pushes specific axes beyond a compensatory range.

From a translational standpoint, the framework offers a way to move beyond severity-based stratification toward dimension-based stratification. In a secondary analysis of the VNS-REHAB trial, lower baseline white matter hyperintensity burden was associated with greater upper-limb motor improvement, supporting the potential value of biomarkers beyond clinical severity in patient stratification ^44^. Within our framework, patients whose profile is dominated by spatial imbalance may be candidates for interventions targeting interhemispheric inhibition, such as inhibitory stimulation of the contralesional hemisphere ^45^, whereas those with prominent temporal rigidity may require strategies aimed at restoring dynamic range and E/I flexibility. The exploratory observations in our pilot cohort, in which sensory and motor challenges produced distinguishable axis-specific responses, provide a preliminary rationale for matching rehabilitation modality to an individual’s dominant axis of dysfunction. These hypotheses warrant future validation in larger, longitudinally followed samples.

Several limitations constrain the strength of our mechanistic inferences. The sample size, particularly for the exploratory task comparisons, is modest; the cross-sectional design precludes tracking axis trajectories over recovery; the asymmetrical trial selection between groups—with strict amplitude screening in healthy participants but complete retention in patients—could differentially affect signal variance and RQA thresholds, though sensitivity analyses confirmed the robustness of our core findings; and scalp EEG, despite the use of ICA in whole-scalp topographic mapping, remains susceptible to volume conduction and limited in spatial specificity ^46^, as the primary two-channel analysis did not employ ICA to avoid overcorrection of focal sensorimotor signals. The physiological interpretations offered here—E/I imbalance and IHI—are therefore inferential bridges from macroscopic dynamics to microcircuit and network mechanisms, not direct measurements. A longitudinal study using transcranial magnetic stimulation combined with EEG (TMS-EEG) linked changes in motor cortical reactivity after stroke to alterations in intracortical inhibition ^47^.Future longitudinal studies combining EEG, structural imaging and TMS-EEG will be needed to test whether the two axes track dissociable recovery processes. With these limitations in mind, the dual-axis LAM framework provides a principled and potentially clinically accessible approach to characterizing the spatial and temporal dimensions of post-stroke neural dynamics..

## Methods

### Participants and data sources

To operationalize the proposed dual-axis state-space framework, we analysed publicly available motor-imagery EEG data cross-sectionally. The main cohort comprised 50 patients with stroke, with 50 healthy participants as a reference. A separate exploratory cohort of seven patients was used to examine responses across three sensorimotor conditions (see “Exploratory task cohort of seven patients”).

Stroke recordings came from a public acute-stroke motor-imagery dataset ^48^, with participant information from Figshare V5 metadata ^49^. All 50 patients had acute cerebral infarction, with onset-to-enrolment intervals of 1–30 days and ages of 31–77 years; 39 were men and 11 women, and 28 had left-sided and 22 right-sided paresis. Baseline clinical measures included NIHSS, MBI, and mRS scores Healthy recordings were from session 1 of OpenBMI motor-imagery offline training ^50, 51^. Two-channel quality screening retained 50 of 54 participants (19–32 years; 29 men, 21 women); the whole-scalp branch retained 53. Original acquisition configurations were retained, without age matching. The original stroke study received ethics approval from Xuanwu Hospital, Capital Medical University (2021-236), and consent for data acquisition and public release ^48^. OpenBMI received Korea University Institutional Review Board approval (1040548-KUIRB-16-159-A-2) and written informed consent ^50^.

### Data acquisition and preprocessing

Stroke EEG was recorded with ZhenTec NT1 at 500 Hz using 29 EEG channels in a 10–10 layout and two electrooculography channels, referenced to CPz with FPz ground ^48^. Each patient contributed 20 paretic-hand motor-imagery trials. Stored MAT segments lasted 8 s: nominally 2 s of instruction preparation, 4 s of imagery, and 2 s of rest. Relative to segment onset, 0–2 s of instruction preparation defined the rest-state (Rest) window and 2–6 s of imagery the task-state (Task) window, including trials with internal event-marker offsets.

OpenBMI recorded 62-channel EEG with BrainAmp at 1000 Hz in a 10–20 layout, with nasion reference and AFz ground ^50^. The training run comprised 100 balanced left-/right-hand trials, each with 3 s of fixation, 4 s of imagery, and 6 ± 1.5 s of rest. We selected right-hand trials; relative to imagery-cue onset, Rest was the −2 to 0 s pre-cue baseline and Task the 0–4 s imagery period.

The motor-cortex channel contralateral to the task hand was the target channel, **Tgt** (Target), and its opposite-hemisphere homologue the comparison channel, **Ref** (Reference). **Tgt/Ref** was C3/C4 for right-sided paresis and healthy right-hand trials, and C4/C3 for left-sided paresis. **Ref** was used for laterality calculations, distinct from the original acquisition reference.

For each stroke trial and channel, the unfiltered 0–2 s baseline mean was subtracted from the complete 8-s signal, followed by fourth-order, zero-phase 0.5–45 Hz Butterworth filtering and window extraction. Healthy signals underwent anti-aliasing low-pass filtering and downsampling to 500 Hz, pre-cue baseline correction, and the same band-pass filter. Left-closed, right-open Rest and Task windows contained 1000 and 2000 samples, respectively.

Healthy trials were excluded if either processed 6-s C3/C4 signal contained non-finite values or absolute amplitudes above 100 μV. Participants with fewer than 20 valid trials were excluded; otherwise, 20 trials were sampled without replacement. All 20 selected paretic-hand trials were retained for stroke participants. Two-channel analyses retained the original reference. The 2000 main-analysis trials were checked for missing and non-finite values before aggregation. Sampling parameters are in Supplementary Methods 1.

Fig. 4b used a separate whole-scalp branch: 26 common channels at 500 Hz underwent CAR, extended Infomax ICA ^52^, AutoReject ^53^, and renewed average referencing and baseline correction. Healthy trials were excluded if rejected or still containing unrepaired abnormal channels; at least 20 valid trials were required. One of 54 healthy participants had 14 remaining trials and was excluded; 20 trials were sampled without replacement for each of the remaining 53. All 50 patients retained 20 trials with quality flags. ICA/AutoReject settings and source-specific filtering order are in Supplementary Methods 1.

### RQA and operationalization of the dual axes

Within the proposed framework, *TR_LAM_* operationalized the temporal slowing axis, whereas |*LI_LAM_*| operationalized the spatial imbalance axis. Both coordinates were derived from *LAM* using the fixed computational definitions below.

We used recurrence quantification analysis (RQA) ^29, 54^ to characterize the state-space structure of the EEG signals. A single-channel series *x* was delay-embedded to reconstruct state vectors:

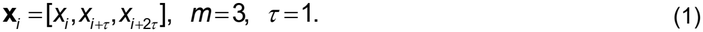

Here, *m* is the embedding dimension and *τ* the embedding delay; one sample corresponds to 2 ms at 500 Hz. The recurrence matrix was constructed using the Chebyshev distance (maximum norm) and threshold *ε*. The main diagonal was set to zero, with Theiler exclusion restricted to that diagonal:

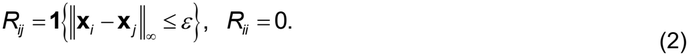

Let *N_R_* denote the number of recurrence points outside the main diagonal, and *P_v_*(*v*) the number of vertical lines of length *v*. *LAM* was defined as the proportion of recurrence points belonging to vertical lines of at least two samples ^29^:

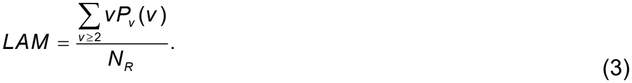

With no off-diagonal recurrence points, *LAM* was undefined (NaN) and recurrence rate was zero; with recurrence points but no qualifying vertical lines, *LAM* was zero.

For each trial and channel, the 2-s Rest and 4-s Task signals were concatenated to determine a threshold shared by the two states:

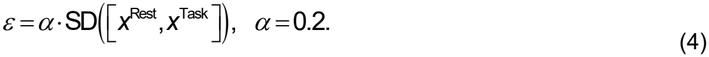

SD is the population standard deviation of the concatenated samples, weighting Rest/Task 1:2. Recurrence matrices were constructed separately for each state, with embedding and line-length parameters fixed across participants.

*TR_LAM_* was defined as the percentage change in target-channel *LAM* from the pre-imagery baseline to motor imagery. |*LI_LAM_*| was defined as the absolute difference between target- and reference-channel *LAM* during motor imagery divided by their sum:

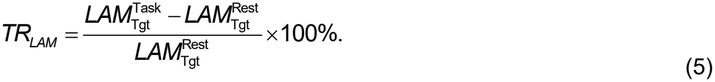

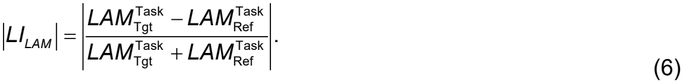

*TR_LAM_* is expressed as a percentage and |*LI_LAM_*| is dimensionless. Non-finite inputs or absolute denominators not exceeding 10^−12^ yielded missing ratios. Features were calculated per trial, with laterality made absolute before averaging 20 trials per participant. Determinism (*DET*) and its derived features are defined in Supplementary Methods 4.

Whole-scalp task-state *LAM* was averaged over 20 trials per participant/channel, then equally across participants. After feature calculation, left/right homologous labels were swapped for left-sided paresis to display the target hemisphere on the left; others retained their labels. Fig. 5 describes patient-cluster centroids minus the two-feature mean of 50 healthy participants. Reactivity differences are in percentage points (pp); laterality differences are dimensionless.

Supplementary Fig. 6 varied the threshold factor to 0.15 or 0.25, and Supplementary Fig. 7 varied the embedding delay to two or four samples (4 or 8 ms), one parameter at a time. All settings retained the original 50 patients and 20 trial records each, excluding invalid zero-baseline trials where needed to prevent division by zero (such as a small subset of trials in subject 37), averaging valid trial-level temporal reactivity and documenting valid-trial counts (Supplementary Methods 3).

### Unsupervised stratification and internal stability

The 50 patients’ *TR_LAM_* and |*LI_LAM_* | were standardized using patient-cohort means and population standard deviations for two-dimensional K-means. Candidates were *K* = 2, 3, and 4, requiring at least five patients per cluster. The highest eligible mean silhouette coefficient determined *K* ^55^, with ties favouring smaller *K*. The original fit used 1000 initializations; clusters were numbered by ascending original-scale temporal-reactivity centroids. Standardization, selection, and assignment used EEG features only.

Cluster stability used 1000 participant-bootstrap replicates: 50 patients were sampled with replacement, K-means was refitted with the original coordinates, standardization and selected *K* fixed, and labels were predicted for all 50 original patients. Hungarian matching maximized membership overlap. Stability was then quantified using the Jaccard index for each matched cluster ^56^. Dispersion, silhouettes, and Jaccard distributions are shown in Supplementary Fig. 3.

### Statistical analysis

Participants were the independent units of inference. Continuous and ordinal variables are summarized as medians and quartiles; categorical variables as counts. Stroke–healthy comparisons and Fig. 3a (mRS ≤ 1 versus mRS > 1) used two-sided Mann–Whitney *U* tests with tie- and continuity-corrected asymptotic *P* values. Fig. 3a also reports Cliff’s *δ* ^57^ with a within-group participant-bootstrap percentile 95% CI.

The two-feature relationship used Pearson correlation and OLS fitting. For Fig. 2b, *H*_0_:*ρ* = 0 was compared with *H*_1_:*ρ* ≠ 0 using a symmetric stretched-beta prior under *H*_1_ ^58^. The Ly–Jeffreys exact method was used to calculate BF_01_ at primary prior scale *κ* = 1 and alternatives 0.5 and 2. Fig. 2a / Supplementary Methods 2 used TOST ^59^ with correlation-scale bounds of ±0.20, alongside a paired-participant bootstrap correlation distribution. LOESS and span comparisons appear in Supplementary Figs. 3 and 4; implementation is in Supplementary Methods 2.

**Fig. 2.**
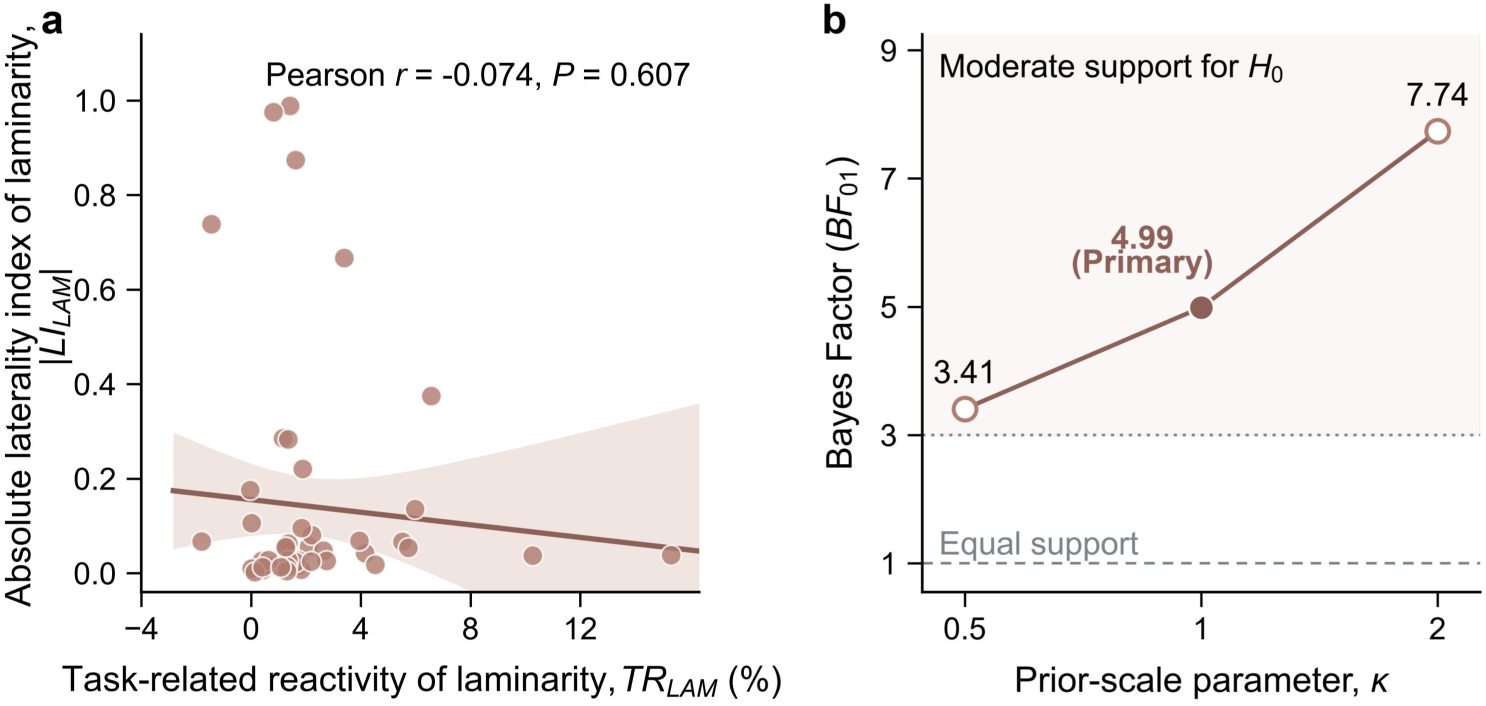
Temporal reactivity and spatial imbalance constitute orthogonal axes of pathological neurodynamics. **a**, Two-dimensional scatter distribution of *TR_LAM_* and |*LI_LAM_*| for the stroke cohort (*n* = 50). The solid line represents the linear regression fit, and the shaded area denotes the 90% CI. Frequentist correlation analysis reveals a negligible linear relationship (Pearson *r* = −0.074, *P* = 0.607; 90% CI [-0.305, 0.164]). Because the 90% CI slightly exceeded the predefined equivalence bounds (±0.20), resulting in an inconclusive TOST outcome, we implemented a Bayesian approach to quantify the evidence for orthogonality. **b**, Bayesian correlation analysis evaluating the evidence for the null hypothesis (*H*_0_: *ρ* = 0). The Bayes factor under the primary prior scale yields *BF*_01_ = 4.99, crossing the threshold (*BF*_01_ > 3) for moderate support for *H*_0_. This Bayesian evidence supports that the spatiotemporal operators evolve as largely orthogonal neurodynamic dimensions.

Unadjusted temporal-reactivity–MBI associations used Pearson correlation and OLS (Fig. 3b). Multiple linear regression modelled MBI against *TR_LAM_*, age and onset-to-enrolment days, using HC3 heteroscedasticity-consistent covariance ^60^. Coefficients, 95% CI, and normal-approximation two-sided Wald *P* values are reported (Fig. 3c). Adjusted plotting and confidence-band construction are described in Supplementary Methods 2.

**Fig. 3.**
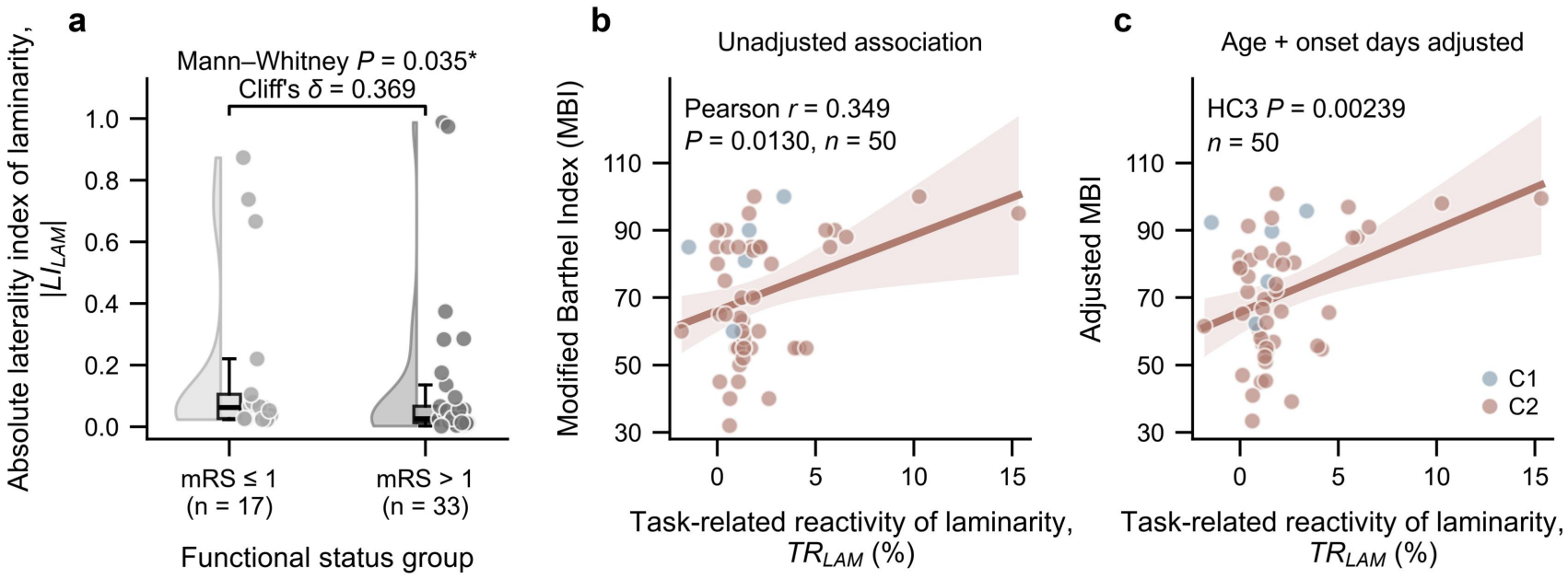
Dual-axis clinical mapping reveals distinct functional correlates of spatiotemporal neurodynamics. **a**, Association between |*LI_LAM_*| and baseline mRS category. Patients were stratified by baseline mRS score (mRS≤1, *n* = 17; mRS > 1, *n* = 33), evaluated using a two-sided Mann-Whitney *U* test (*U* = 384, *P* = 0.0349, Cliff’s *δ* = 0.369, 95% CI 0.073–0.647; effect oriented mRS ≤ 1 minus mRS > 1). The mRS ≤ 1 group had a higher median (0.0628 versus 0.0268), whereas the mRS > 1 group included the highest extreme values (maximum 0.9885 versus 0.8740). **b**, Association between *TR_LAM_* and activities of daily living (Modified Barthel Index, MBI; *n* = 50). Ordinary least squares (OLS) regression indicates a positive linear trend (Pearson *r* = 0.349, unadjusted *P* = 0.0130). The shaded band is the pointwise 95% CI for mean MBI. **c**, Association adjusted for age and days since stroke (*n* = 50): *β* = 2.473 MBI points per percentage-point increase in *TR_LAM_*, HC3 95% CI 0.877–4.070, *P* = 0.00239 (two-sided normal Wald test). Scatter values remove the fitted age and onset-day contributions centered at their cohort means; the shaded band is the pointwise 95% CI for mean MBI. Blue and red points in **b** and **c** denote C1 (*n* = 5) and C2 (*n* = 45), respectively. Holm-adjusted *P* values for **a** and **b** were 0.0349 and 0.0260, respectively. Together, these findings dissociate the clinical correlates of spatial imbalance and temporal reactivity.

Fig. 4c and Supplementary Table 1 share the selected partition and statistical results. Between-cluster comparisons of age, onset-to-enrolment days, NIHSS, MBI, and mRS used two-sided permutation Mann–Whitney *U* tests, reporting exploratory unadjusted *P* values and Cliff’s *δ* (C1 minus C2). Sex distributions were compared using a two-sided Fisher exact test; paretic-side counts were descriptive. |*LI_LAM_*| was compared between patients with left- and right-sided paresis using Welch’s *t* test and pooled-SD Cohen’s *d* (left minus right). Permutation implementation is in Supplementary Methods 2.

**Fig. 4.**
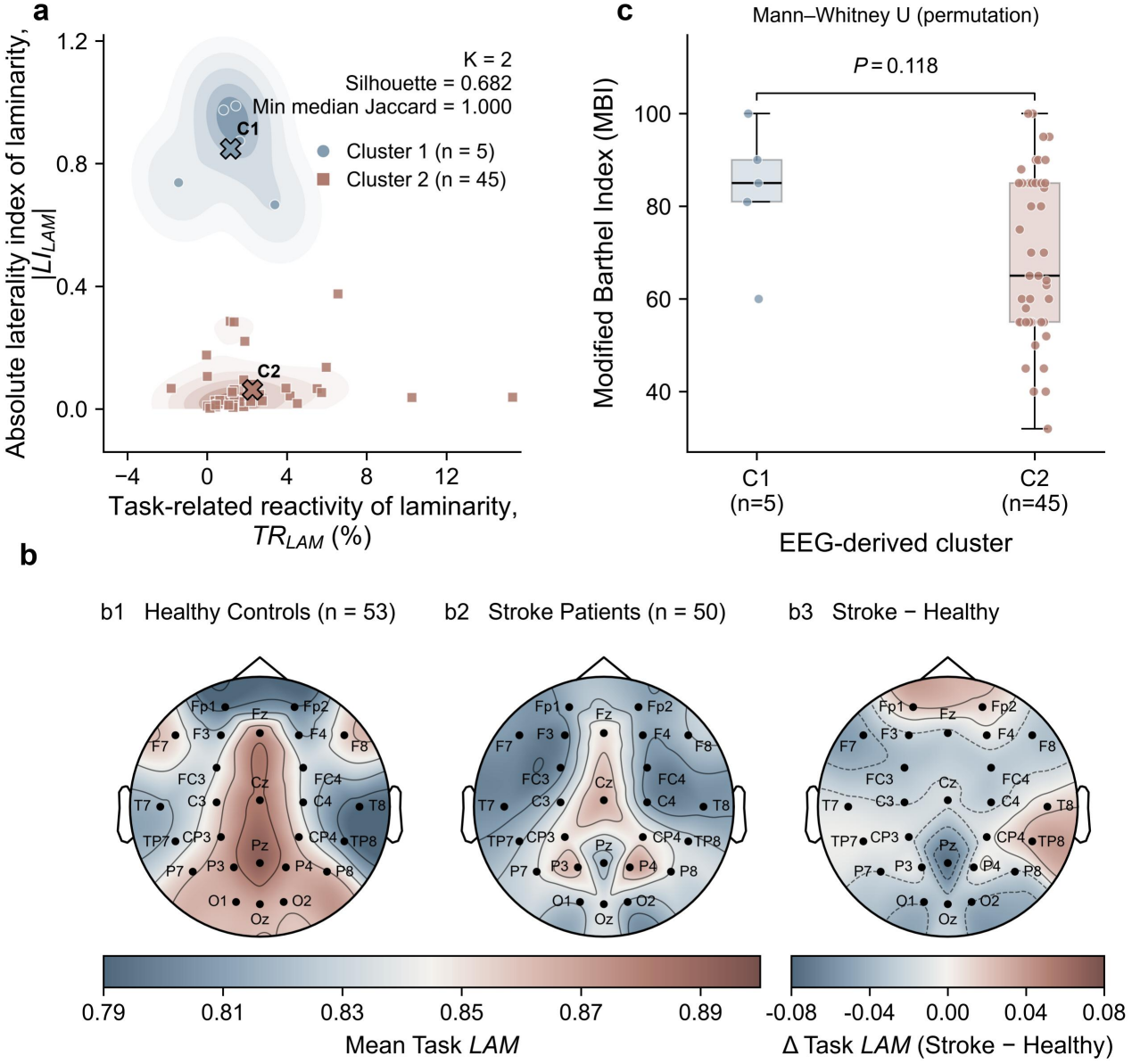
EEG feature groups primarily reflect heterogeneity in spatial laterality. **a**, *TR_LAM_* and |*LI_LAM_*| in 50 patients (C1, *n =* 5; C2, *n =* 45). Crosses mark centroids; coloured regions show Scott-bandwidth two-dimensional relative kernel density estimates. K-means clustering was applied to standardized features, selecting the highest mean silhouette among *K* = 2–4 solutions with at least five patients per cluster. The minimum cluster-median Jaccard is 1.000; full distributions are in Supplementary Fig. 3. **b**, Task-state *LAM* across 26 channels from the independent whole-scalp common average reference (CAR)/ independent component analysis (ICA)/ AutoReject branch: **b1**, healthy *n =* 53; **b2**, stroke *n =* 50; **b3**, stroke minus healthy. Twenty-trial participant means are averaged equally within groups; patient channels are aligned by target hemisphere. Colourbar ranges are 0.79–0.90 for **b1/b2** and −0.08 to 0.08 for **b3**. Electrode coordinates are schematic; interpolated maps are descriptive means. **c**, MBI by cluster; points are patients, boxes interquartile ranges, centre lines medians and whiskers follow the 1.5-interquartile-range rule. Two-sided permutation Mann–Whitney *U* test (100,000 reallocations): *U* = 161, unadjusted *P* = 0.118, Cliff’s *δ* = 0.431 (C1 minus C2). Exploratory comparisons are unadjusted and share Supplementary Table 1 results; MBI did not enter clustering. *K*, cluster number; C1/C2, clusters 1/2.

**Fig. 5.**
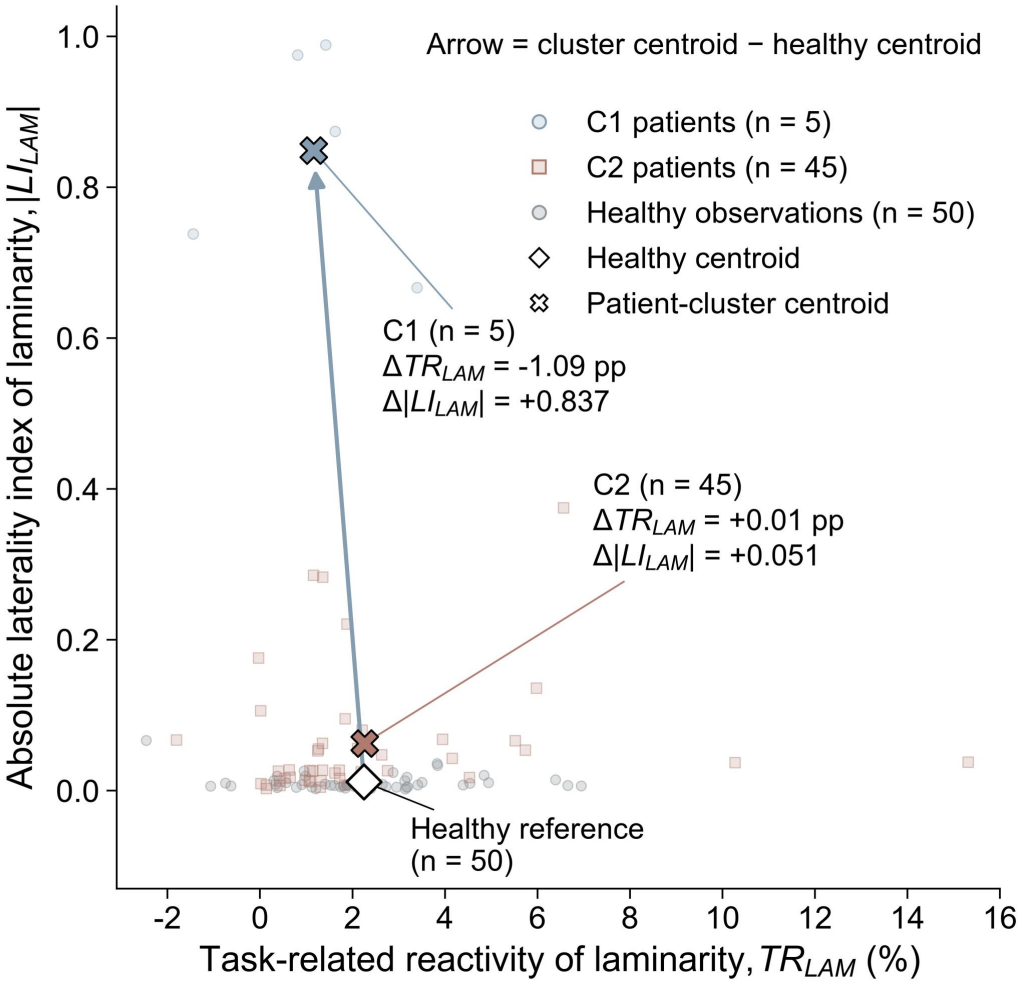
Cluster-centroid offsets from the healthy reference are predominantly spatial. The x-axis shows *TR_LAM_* (%) and the y-axis |*LI*_LAM_|. Grey circles represent healthy participants (*n* = 50), blue circles represent C1 patients (*n* = 5), and red squares represent C2 patients (*n* = 45). The diamond is the arithmetic healthy centroid and crosses are patient-cluster centroids. Arrows extend from the healthy centroid to each patient centroid and represent cross-sectional cluster-minus-healthy mean differences. C1: Δ*TR_LAM_* = −1.09 percentage points and Δ |*LI_LAM_* |= +0.837; C2: Δ *TR*_LAM_ = +0.01 percentage points and Δ |*LI_LAM_*| = +0.051. Participant coordinates summarize 20 trials. Laterality and its differences are dimensionless. *Δ*, difference from the healthy mean; pp, percentage points, used for temporal-reactivity offsets in the figure.

The two unadjusted *P* values in Fig. 3a,b additionally formed one Holm sensitivity-correction family ^61^; adjusted models and parameter-sensitivity analyses report unadjusted *P* values separately. Supplementary Fig. 5 applied Benjamini–Hochberg (BH) false-discovery-rate correction ^62^ to all 20 Spearman tests of four features (*TR_LAM_*, *TR_DET_*, |*LI_LAM_*|, |*LI_DET_*|) against age, onset-to-enrolment days, NIHSS, MBI and mRS. Overall/within-cluster time-since-onset analyses in Supplementary Table 1 are detailed in Supplementary Methods 2. Supplementary Fig. 1 describes within-cohort single-feature discrimination by empirical ROC curves and AUC, with stroke as the positive class and scores oriented as −*TR_LAM_*, −*TR_DET_* and |*LI_LAM_* |. Supplementary Fig. 2 compares complete two-channel and whole-scalp pipelines in the same 100 participants, then extends the latter to 53 healthy participants and 50 patients. Each pipeline retains its established trials. Supplementary Fig. 8 compares whole-scalp spatial distributions in 53 healthy participants and the fixed 50-participant subset (Supplementary Methods 2). Statistical significance was assessed at the 0.05 level using the *P* value (unadjusted or Holm-adjusted) or the *q* value (Benjamini–Hochberg-adjusted), as specified for each analysis.

### Exploratory task cohort of seven patients

The exploratory cohort comprised seven patients with left-hemisphere stroke: five from Science Data Bank ^63^ and two newly recorded under the same experimental and hardware protocol. PN-NET recorded 128-channel EEG in a 10–05 layout at 1024 Hz during separate rest and three right-hand tasks: 40-Hz fingertip vibration, active finger flexion, and their combination.

EEG preprocessing for all seven participants included auxiliary-channel exclusion, 128-channel average referencing, anti-aliasing resampling to 500 Hz, and fourth-order, zero-phase 0.5–45 Hz Butterworth filtering. EVENT defined rest and four task blocks per condition. Complete non-overlapping 2-s windows started at block onset; trailing and interblock segments were discarded. Included windows had finite C3/C4 values, non-zero variance, and absolute amplitudes ≤100 μV.

**Tgt/Ref** was C3/C4. RQA embedding, distance, and line lengths followed the main analysis; each participant/channel shared a threshold of 0.20 times the population standard deviation of an equal-weight four-state mixture (Supplementary Methods 3). Task-state *LAM* was averaged over windows within blocks, then equally over four blocks. Condition-level temporal reactivity used the mean *LAM* across all valid separately recorded Rest windows. Absolute laterality was aggregated from windows to blocks to conditions.

Task conditions were compared using exact within-participant Friedman tests with Kendall’s *W*, and exact two-sided paired Wilcoxon signed-rank contrasts with rank-biserial correlations. Three contrasts per feature formed separate Holm families. Plots show condition means; inference uses individual paired values. The public supplementary-data study received ethics approval from the University of Science and Technology Beijing (2026-4-150) and Beijing Bo’ai Hospital (2026-057-01), followed the Declaration of Helsinki, obtained written informed consent, and anonymized data. The same approvals covered the two newly recorded participants, both of whom provided written informed consent.

## Data availability

The main-cohort stroke EEG data are available from Figshare (https://doi.org/10.6084/m9.figshare.21679035). Participant metadata used in this study were taken from V5 (https://doi.org/10.6084/m9.figshare.21679035.v5). Healthy EEG data are available from OpenBMI through GigaDB (https://doi.org/10.5524/100542). Data for five participants in the exploratory cohort were obtained from Science Data Bank (https://doi.org/10.57760/sciencedb.35072). Raw EEG data from the two newly recorded supplementary participants are not yet publicly available but can be obtained from the corresponding author upon reasonable request.

## Code availability

The analyses were performed in Python using the packages and versions listed in Supplementary Methods 5. Custom scripts were used to compute the EEG features and perform patient clustering. These scripts are not currently publicly available.

## Acknowledgements

We thank the seven patients who participated in the exploratory study. We also thank the research teams who made the stroke and healthy control EEG datasets publicly available.

## Author contributions

Q.L.: Conceptualization, project administration, writing – original draft, and writing – review and editing. S.Y.L.: Formal analysis, visualization, and writing – original draft. J.H.Z.: Supervision and project administration. X.Y.L.: Investigation and data curation for the seven-patient exploratory cohort. L.L.G.: Scientific guidance on methodological robustness, interpretation of findings, and potential clinical applications. Y. Zhang, W.Y.L., W.M.L., H.T.L., Y. Zhao, R.J., J.X., Y.Y.Z., D.S.X., and K.W.: Scientific consultation and feedback on the study.

