## Supplementary Information for "Spatial and temporal brain dynamics for stroke patient stratification"

#### Supplementary Methods 1 Preprocessing and trial-sampling parameters

Healthy EEG recordings were obtained from the OpenBMI dataset[1], and recordings from the main stroke cohort were obtained from the dataset of Liu and Lv[2]. Healthy two-channel anti-aliasing used a Butterworth low-pass filter with passband and stopband edges of 200 and 225 Hz, with respective attenuation requirements of 1 and 60 dB. NumPy sampling seeds were 20260715 plus the original numeric participant ID; the whole-scalp branch used 20260731 plus ID, shared by ICA and AutoReject. Original trial IDs were retained. Whole-scalp ICA was fitted to a 1–45 Hz average-referenced copy, retaining components covering 99% cumulative explained variance and removing at most two ocular candidates. ICA was applied to healthy average-referenced data before prefiltering, and to stroke 1–45 Hz data, followed by baseline correction and fourth-order, zero-phase 0.5–45 Hz Butterworth filtering. Ocular detection used 1–10 Hz signals: absolute correlation thresholds were 0.50 for healthy Fp1/Fp2 proxies, and 0.40 for stroke electrooculography and 0.50 for stroke frontopolar proxies.

AutoReject[3] searched one, two or four interpolated channels and eight equally spaced consensus values from 0.2 to 0.9, using up to five cross-validation folds. Subsequent screening, rereferencing and baseline correction followed the main text. Supplementary Fig. 2 extracted C3/C4 from this 26-channel branch using the primary RQA, feature and aggregation rules.

#### Supplementary Methods 2 Resampling and statistical implementation

Original K-means used seed 20260729; bootstrap models used 100 initializations and Jaccard sampling seed 20261029. Supplementary Fig. 3 displays dispersion for $K = 1–6$; formal selection follows the main text. Fig. 4a uses Scott-bandwidth two-dimensional kernel-density contours.

The correlation distribution used 5000 paired-participant bootstrap replicates (seed 20260729). TOST was calculated on the Fisher-z scale with standard error $\frac{1}{\sqrt{n-3}}$, taking the larger one-sided $P$[4]. Its 90% interval was back-transformed to the correlation scale, separately from the bootstrap distribution.

For Fig. 2b, the two-sided Bayes factor for $H_1$ ($\rho \neq 0$) relative to $H_0$ ($\rho = 0$) was calculated from the sample Pearson correlation $r$ and the number of participants $n$. Under $H_1$, $(\rho + 1)/2$ followed a beta distribution with both shape parameters equal to $1/\kappa$. With $a = (n - 1)/2$ and $c = n/2 + 1/\kappa$, the Ly–Jeffreys exact Bayes factor was

$$BF_{10} = \frac{2^{1-2/\kappa}\sqrt{\pi}\,\Gamma(a+1/\kappa)}{B(1/\kappa,1/\kappa)\Gamma(c)}\,{}_2F_1(a,a;c;r^2) \tag{S1}$$

Here, B, Γ and ${}_2F_1$ denote the beta, gamma and Gauss hypergeometric functions, respectively. The calculation used scipy.special.betaln, gammaln and hyp2f1[5]. Evidence for $H_0$ was reported as $BF_{01} = 1/BF_{10}$. The primary analysis used $\kappa = 1$, with $\kappa = 0.5$ and 2 used for sensitivity analyses.

Pointwise OLS mean bands were t-based: 90% for Fig. 2a and 95% for Fig. 3b and Supplementary Figs. 6 and 7. Fig. 3c fixed covariates at cohort means, removed fitted contributions of covariate deviations from plotted observations, and used full-model HC3 covariance[6] for its 95% mean band.

LOWESS[7] retained all observations with it = 1: frac = 0.6 in Supplementary Fig. 3 and 0.4, 0.6 and 0.8 in Supplementary Fig. 4.

Fig. 3a’s Cliff’s $\delta$[8] interval used 2000 independent within-group participant-bootstrap replicates (seed 20260829). Fig. 4c/Supplementary Table 1 used 100000 label permutations for $U$ tests (seed 20261009), with C1 first. Ties were retained; randomized $P$ values used plus-one correction and twice the smaller one-sided tail.

Supplementary Table 1 time-since-onset associations used two-sided Spearman tests: asymptotic $P$ overall, all 120 pairings in C1 and 99999 randomized pairings in C2. Absolute correlation determined two-sided extremeness, with plus-one correction for randomization and unadjusted $P$ reporting. Respective seeds were 20260913 and 20260914.

Supplementary Figs. 1 and 2 used 10000 group-stratified participant-bootstrap replicates and percentile 95% intervals. Supplementary Fig. 2 used identical indices for both pipelines in the common 100 participants to estimate CAR-minus-original AUC differences and intervals; 103 participants were resampled separately. Supplementary Fig. 1 used seed 20260814; Supplementary Fig. 2 used base seed 20260815, adding 1000, 1001 and 1002 for matched-100 comparisons in the main-text feature order.

Supplementary Fig. 8 retained Fig. 4b’s mapping, interpolation and equal-weight aggregation; the fixed 50 excluded healthy-12, healthy-13 and healthy-47. Differences were 53 minus 50 participants across 26 channel means, with descriptive Pearson/Spearman correlations, root mean square difference and maximum absolute difference. Samples were nested.

### Supplementary Methods 3 Parameter sensitivity and seven-patient task implementation

Supplementary Figs. 6 and 7 used the preprocessed inputs verified at primary parameters, calculating $TR_{LAM}$ per trial and averaging valid values per patient. Sub-37 had six zero-Rest-*LAM* trials at threshold factor 0.15: 20 total, 14 valid trials. At $\tau = 2$, four values were undefined: 20 total, 16 valid trials. All other patients/settings had 20 valid values. All 20 rows, missingness reasons and valid counts were retained, with the same 50 patients analysed. Two-sided Pearson tests report unadjusted $P$; OLS bands follow Supplementary Methods 2.

EDF files from the seven-patient dataset[9] were processed after excluding PHOTIC, STIMERP, STIMTMS and EVENT auxiliary channels. Rest spanned the two code-100 trigger onsets. Each task file contained two occurrences of each code 100/101/102/103; each pair delimited one block, with condition determined by file. Complete 2-s windows followed actual event durations.

The threshold shared across the four states was constructed from the within-state population means $\mu_k$ and variances $\sigma_k^2$, with $k$ indexing rest and the three tasks:

$$\bar{\mu} = \frac{1}{4}\sum_{k=1}^{4} \mu_k, \quad \varepsilon = 0.2\sqrt{\frac{1}{4}\sum_{k=1}^{4}\left[\sigma_k^2 + (\mu_k - \bar{\mu})^2\right]}. \tag{S2}$$

This threshold was fixed across states/windows within participant/channel. Exact Friedman tests enumerated $6^7 = 279936$ condition-label allocations. Paired Wilcoxon tests used exact sign flips of non-zero differences, retaining tied ranks. Rank-biserial correlation was the positive-minus-negative rank sum divided by their sum, oriented as the first plotted condition minus the second.

### Supplementary Methods 4 Determinism and derived features

*DET* is the proportion of recurrence points outside the main diagonal that belong to qualifying diagonal lines [10]. Let $P_d(l)$ denote the number of diagonal lines of length $l$. Then:

$$DET = \frac{\sum_{l \geq 2} l P_d(l)}{N_R}. \tag{S3}$$

Minimum diagonal-line length was two samples; recurrence matrices, distance and thresholds followed the main text. *DET* was NaN without off-diagonal recurrence points, or zero when points existed but no qualifying diagonal lines did .

We calculated the task-related reactivity of determinism ( $TR_{DET}$ ) and the absolute laterality index of determinism ( $|LI_{DET}|$ ) by substituting *DET* for *LAM* in the two primary formulas. Reactivity measured the percentage change in target-channel *DET* from baseline to motor imagery. Absolute laterality measured the absolute difference between target- and reference-channel *DET* during motor imagery divided by their sum. We applied the same denominator checks and missingness rules. We calculated both measures per trial and took the absolute laterality value before averaging across the 20 trials for each participant. $TR_{DET}$ entered Supplementary Figs. 1 and 2 ROC analyses; both entered Supplementary Fig. 5 screening.

### Supplementary Methods 5 Software environment

Analyses used Python 3.11.15, NumPy 2.4.6, pandas 2.3.3, SciPy 1.17.1, MNE 1.12.1, AutoReject 0.4.4, scikit-learn 1.9.0 and statsmodels 0.14.6. Parameters, original participant and trial identifiers, and quality records were saved with each analysis branch.

Receiver operating characteristic analysis compared the three features on a common scale of healthy–stroke discrimination (Supplementary Fig. 1). The area under the curve was 0.865 for $|LI_{LAM}|$ (95% CI, 0.788–0.931), 0.595 for $TR_{LAM}$ (0.481–0.709) and 0.616 for $TR_{DET}$ (0.500–0.728). $|LI_{LAM}|$ had the highest AUC point estimate, complementing the between-cohort distributional contrast in Fig. 1.

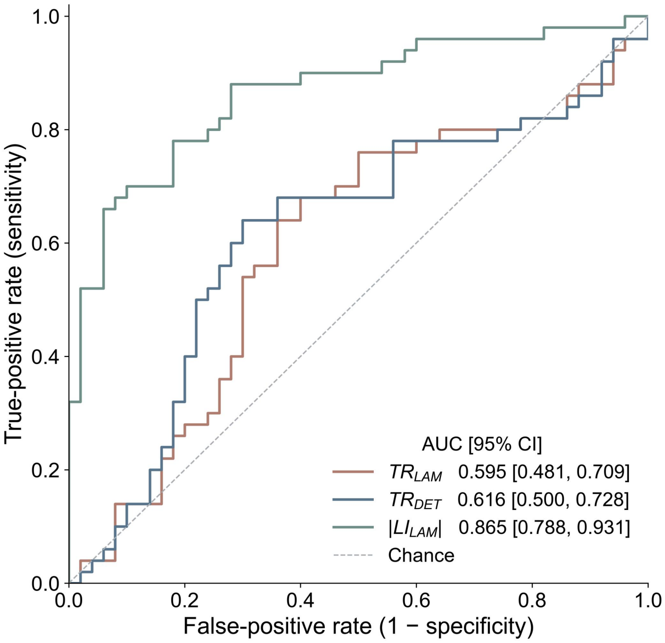


**Supplementary Fig. 1 Absolute laterality has the highest within-cohort AUC among the three features**

The same 50 healthy and 50 stroke participants contribute one 20-trial summary per feature. Empirical ROC step curves treat stroke as the positive class, using scores $-TR_{LAM}$, $-TR_{DET}$ and $+|LI_{LAM}|$. The axes show false-positive rate and sensitivity; the diagonal marks AUC = 0.5. Corresponding AUCs are 0.5952, 0.6164 and 0.8648, with legend 95% CIs of 0.4812–0.7088, 0.50039–0.7284 and 0.7884–0.93081, calculated using 10000 cohort-stratified participant-bootstrap percentile replicates. Each curve uses all 100 participants and estimates within-cohort single-feature discrimination; no between-curve hypothesis test is performed. ROC, receiver operating characteristic; AUC, area under the ROC curve; *DET*, determinism.

We compared the original two-channel analysis with the whole-scalp CAR/ICA/AutoReject pipeline in the same 100 participants, then examined the change after expanding the healthy sample from 50 to 53 (Supplementary Fig. 2). The AUC for $|LI_{LAM}|$ decreased from 0.865 under the original pipeline to 0.651 under the whole-scalp pipeline, a paired difference of −0.214 (95% CI, −0.299 to −0.132). With the expanded healthy sample, the latter pipeline yielded an AUC of 0.668. The difference between pipelines in the matched sample exceeded the AUC change associated with the three additional healthy participants.

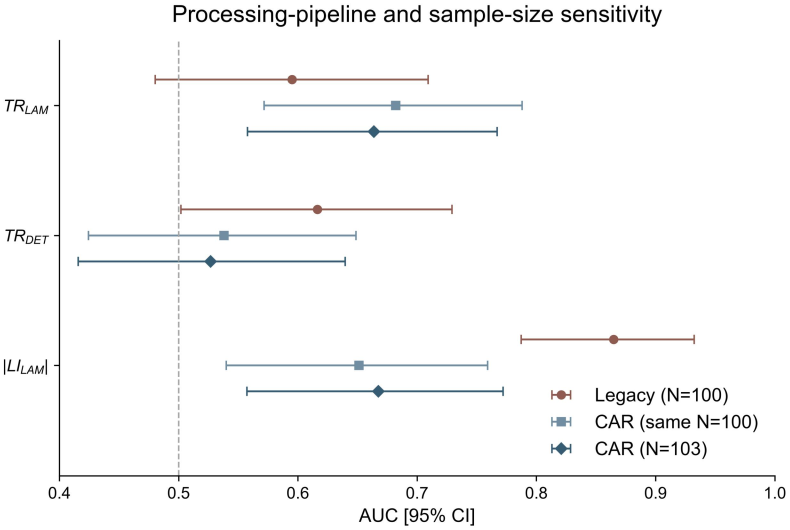



**Supplementary Fig. 2 Spatial-feature AUC changes across EEG processing pipelines**

The three settings are Legacy (original two-channel branch; 50 healthy, 50 stroke), whole-scalp CAR/ICA/AutoReject in the same 100 participants, and its extension to 103 (53 healthy, 50 stroke). Rows show $TR_{LAM}$, $TR_{DET}$ and $|LI_{LAM}|$; points are AUCs, horizontal lines group-stratified participant-bootstrap percentile 95% intervals (10000 replicates), and the dashed line AUC = 0.5. Positive class and score directions follow Supplementary Fig. 1. Paired resampling of the common 100 estimated between-pipeline AUC differences; CAR minus Legacy for $|LI_{LAM}|$ was −0.2136 (95% CI approximately −0.299 to −0.132). Each branch retains its established trials. Differences involve referencing, ICA and artefact handling, so complete pipelines are compared.

Cluster-number comparisons and resampling further characterized the two-cluster structure in Fig. 4. Among solutions meeting the minimum-size rule, $K = 2$ had a mean silhouette of 0.682 versus 0.678 for $K = 3$; $K = 4$ failed the rule because its smallest cluster contained two participants (Supplementary Fig. 3a–c). Mean bootstrap Jaccard indices were 0.656 for C1 and 0.936 for C2, indicating greater membership consistency in C2 (Supplementary Fig. 3d).

The 90% CI for Pearson’s correlation, −0.305 to 0.164, was not fully contained within the equivalence bounds of −0.20 to 0.20 (TOST $P = 0.190$; Supplementary Fig. 3e), so equivalence within these bounds was not established. The LOESS curve showed local fluctuations alongside the weak overall linear association (Supplementary Fig. 3f); sensitivity to the smoothing span is shown in Supplementary Fig. 4.

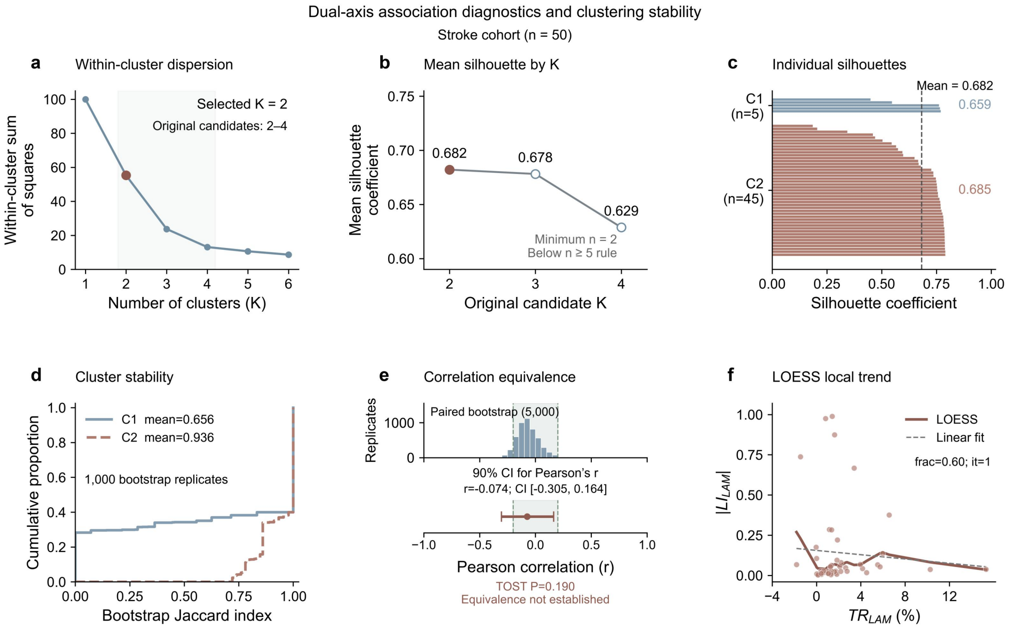


**Supplementary Fig. 3 The two-cluster solution meets the selection rule and shows cluster-specific resampling consistency**

All analyses include 50 stroke patients. **a**, Within-cluster sums of squares for $K$ = 1–6. **b**, Mean silhouette coefficients[11]; formal candidates were $K$ = 2–4, and $K = 4$ failed the five-patients-per-cluster requirement. **c**, Individual silhouettes for C1 ($n = 5$) and C2 ($n = 45$); dashed line, overall mean 0.682. **d**, Cluster-level Jaccard empirical cumulative distributions[12] from 1000 participant-bootstrap replicates: medians 1.000 in both clusters, means 0.656/0.936, with 34.3% of C1 values below 0.5. Resampling and matching follow Methods. **e**, Top: Pearson correlations from 5000 paired-participant bootstrap replicates. Bottom: observed $r = -0.07445$ and its Fisher-z-derived 90% CI back-transformed to the correlation scale (−0.30454 to 0.16385). Green denotes ±0.20 equivalence bounds; TOST $P = 0.18983$ did not establish equivalence within these bounds. **f**, Patient observations, LOESS local trend (frac = 0.60, it = 1) and linear reference. Panels **a**–**d** are algorithmic descriptions; **e** is a single equivalence test, without cross-panel multiplicity adjustment. LOESS, locally weighted smoothing; TOST, two one-sided tests for equivalence; frac, local observation fraction; it, robustness-iteration parameter.

We compared three LOESS spans in the same 50 patients to assess the dependence of the local fit in Supplementary Fig. 3 on smoothing scale (Supplementary Fig. 4). Fits at frac = 0.40 and frac = 0.60 retained more pronounced fluctuations at low $TR_{LAM}$, whereas frac = 0.80 produced a smoother curve. The fits converged at higher $TR_{LAM}$, indicating that span-dependent changes in local shape were concentrated in the lower temporal-reactivity range.

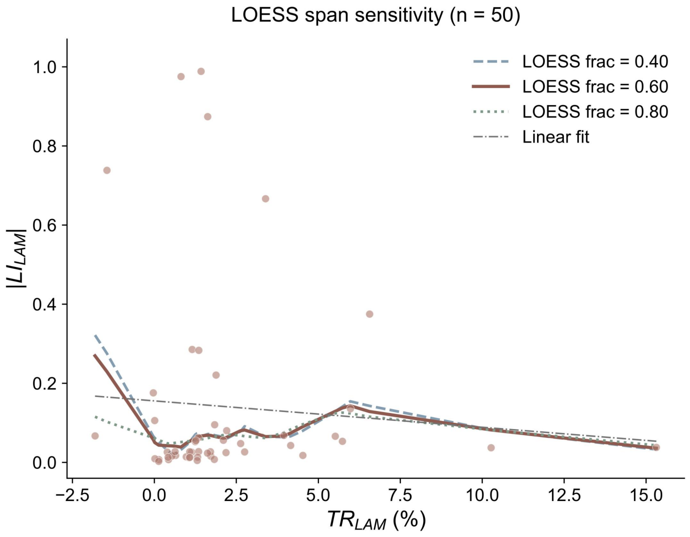


**Supplementary Fig. 4 LOESS span primarily changes local fluctuations in the two-feature relationship**

$TR_{LAM}$ versus $|LI_{LAM}|$ in 50 stroke participants, with one point per participant. LOESS curves, implemented using LOWESS, use frac = 0.40, 0.60 and 0.80 with it = 1, alongside an OLS linear reference. Colours and line styles distinguish spans. All observations are retained and fits are restricted to the observed range. Curves describe local trends; confidence bands are not plotted.

We extended association screening to four EEG features and five clinical or demographic variables, yielding 20 Spearman tests (Supplementary Fig. 5). The largest absolute coefficient was between $TR_{DET}$ and age ($\rho = -0.363$, unadjusted $P = 0.00947$), with BH-adjusted $q = 0.189$. The $TR_{LAM}$–MBI rank correlation was positive ($\rho = 0.270$, unadjusted $P = 0.0577$, $q = 0.341$), consistent in direction with the Pearson analysis in Fig. 3. None of the 20 tests reached the BH-adjusted significance threshold.

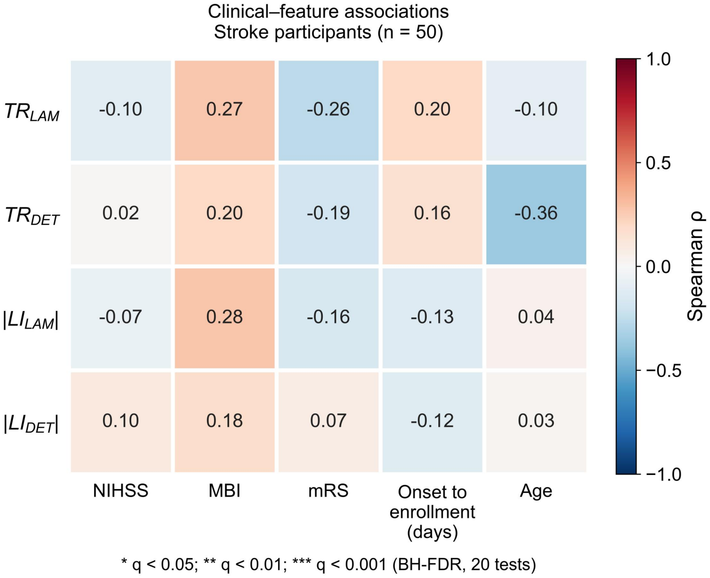


**Supplementary Fig. 5 Rank associations of EEG features with clinical and demographic variables**

Spearman heatmap for 50 patients. Rows: $TR_{LAM}$, $TR_{DET}$, $|LI_{LAM}|$, $|LI_{DET}|$; columns: NIHSS, MBI, mRS, onset-to-enrolment days and age. Colours/cell values represent $\rho$ on a −1 to 1 scale. Two-sided asymptotic tests retain tied ranks; all 20 form one Benjamini–Hochberg false-discovery-rate family[13]: $*q < 0.05$, $**q < 0.01$, $***q < 0.001$; all $q \geq 0.18939$. This family is separate from the Fig. 3a,b Holm family. NIHSS, National Institutes of Health Stroke Scale; BH, Benjamini–Hochberg; FDR, false discovery rate.

We varied the recurrence threshold to examine the parameter dependence of the MBI association. At $\varepsilon = 0.15 \times$ SD and $\varepsilon = 0.25 \times$ SD, Pearson correlations between $TR_{LAM}$ and MBI were positive: $r = 0.320$ ($P = 0.0235$) and $r = 0.373$ ($P = 0.00757$), respectively (Supplementary Fig. 6). Relative to $r = 0.349$ at the primary setting, the direction was retained while association strength changed with threshold. At the lower threshold, six sub-37 trials had undefined $TR_{LAM}$; that participant’s value was averaged over 14 valid trials. Both panels retain all 50 patients.

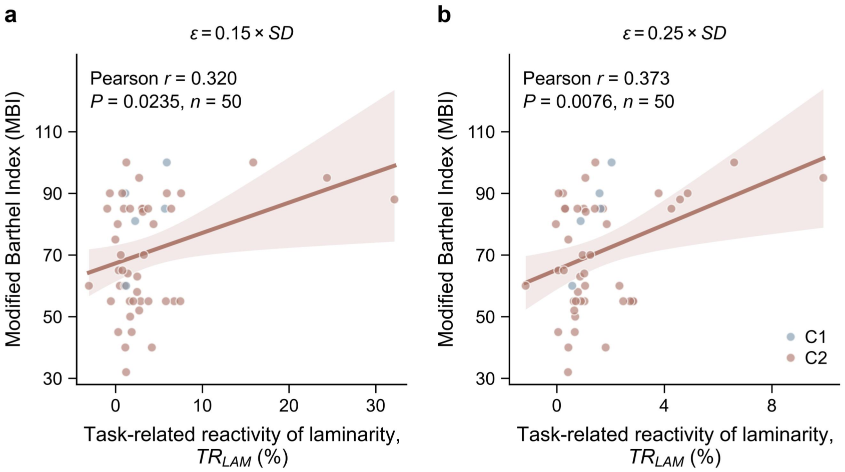


**Supplementary Fig. 6 Temporal reactivity shows positive Pearson associations with MBI at both recurrence thresholds**

**a**, $\varepsilon$ = 0.15 × SD. **b**, $\varepsilon$ = 0.25 × SD. Other parameters follow the primary analysis ($m$ = 3, $\tau$ = 1 sample). Both panels include the same 50 patients; points are patient means of valid trial $TR_{LAM}$. In **a**, six sub-37 trials had zero Rest *LAM*: 20 total, 14 valid trials, averaged over those 14. All 20 records and six undefined-value flags are retained. All other patients/settings have 20 valid trials. Lines are OLS fits; shading is the t-based pointwise 95% mean confidence band. Two-sided Pearson results: **a**, $r$ = 0.319888, $P$ = 0.0235369; **b**, $r$ = 0.373390, $P$ = 0.0075662. Unadjusted $P$ values are separate from the main-text Holm family. SD, standard deviation; ε, recurrence threshold; m, embedding dimension; τ, embedding delay. Blue and brown-red points identify C1 ($n$ = 5) and C2 ($n$ = 45), respectively, using the primary-parameter cluster assignments.

We varied the embedding delay between two and four samples to examine how reconstruction timing affected the MBI association (Supplementary Fig. 7). Fitted $TR_{LAM}$–MBI slopes were positive under both settings, with different association strengths. At $\tau$ = 2, Pearson $r$ = 0.224 and $P$ = 0.117; sub-37 had $TR_{LAM}$ of approximately 108.02% after averaging 16 valid trials, extending the observed range. At $\tau$ = 4, $r$ = 0.366 and $P$ = 0.00901. Changing the embedding delay altered both the range of temporal reactivity and the strength of its association with MBI.

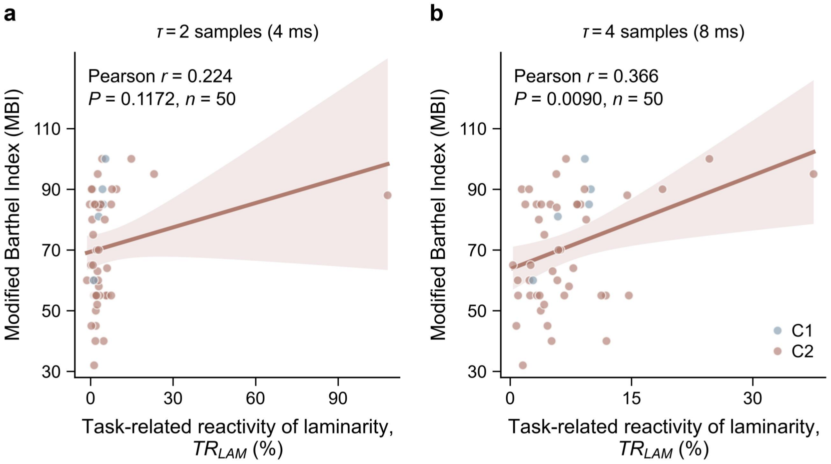


**Supplementary Fig. 7 The temporal-reactivity range and MBI association change with embedding delay**

**a**, $\tau = 2$ samples (4 ms). **b**, $\tau = 4$ samples (8 ms), at 500 Hz. Other primary settings are retained ($m = 3$, $\varepsilon = 0.20 \times$ SD). Both panels include the same 50 patients; points are patient means of valid trial $TR_{LAM}$. In **a**, four sub-37 trials had zero Rest *LAM*: 20 total, 16 valid trials, averaged over those 16. All 20 records and four undefined-value flags are retained. All other patients/settings have 20 valid trials; x limits retain every patient. Lines show unadjusted OLS; shading is the t-based pointwise 95% mean confidence band. Two-sided Pearson results: **a**, $r = 0.224407$, $P = 0.117181$; **b**, $r = 0.365682$, $P = 0.0090147$. Unadjusted $P$ values are separate from the main-text Holm family. Blue and brown-red points identify C1 ($n = 5$) and C2 ($n = 45$), respectively, using the primary-parameter cluster assignments.

We compared mean task-state *LAM* under the same whole-scalp pipeline to relate the 53-participant healthy reference in Fig. 4b to the fixed 50-participant main-analysis subset (Supplementary Fig. 8). The principal spatial patterns were similar: the descriptive Pearson correlation across 26 channel means was 0.99978, the root mean square difference was 0.00341 and the maximum absolute channel difference was 0.00645. The three additional healthy participants did not change the principal topographic pattern; the difference map showed the direction and magnitude of channel-level mean shifts.

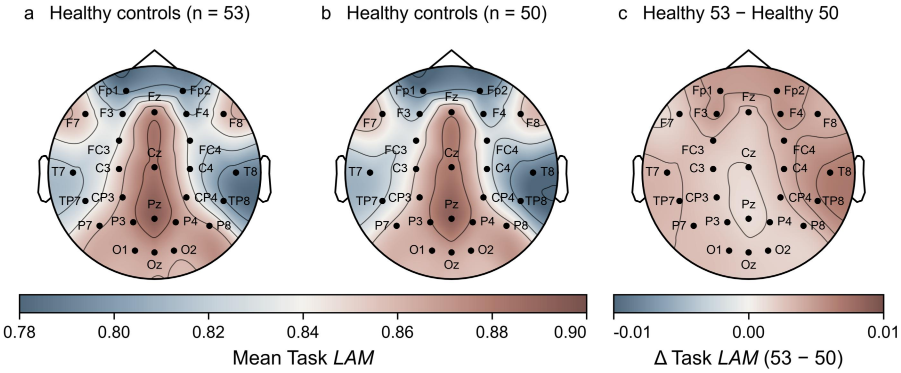


**Supplementary Fig. 8 Mean *LAM* topography is similar in 53 healthy participants and their fixed 50-participant subset**

**a**, 53 healthy participants. **b**, Their fixed 50-participant subset. **c**, Differences in 26-channel Task *LAM* means (53 minus 50). Twenty-trial participant means are averaged equally within groups; mapping, interpolation and palette follow Fig. 4b. Scales are 0.78–0.90 for a/b and −0.01 to 0.01 for **c**. Descriptive Pearson $r = 0.999782$, Spearman $\rho = 0.998632$, RMSE = 0.00340755 and maximum absolute difference 0.00644936. Samples are nested; correlations describe spatial similarity. Subset membership is specified in Supplementary Methods 2. RMSE, root mean square difference.

In the exploratory cohort of seven stroke participants, we compared responses to 40-Hz vibration, active finger flexion and their combination (Supplementary Fig. 9). Mean $TR_{LAM}$ was highest during the combined condition, whereas mean $|LI_{LAM}|$ was highest during active flexion. Individual trajectories varied in direction and magnitude. Both features yielded exact Friedman $P = 0.486$ and Kendall’s $W = 0.143$; all three paired contrasts within each feature had Holm-adjusted $P \geq 0.656$. Neither the omnibus nor the paired tests detected a significant difference between task conditions.

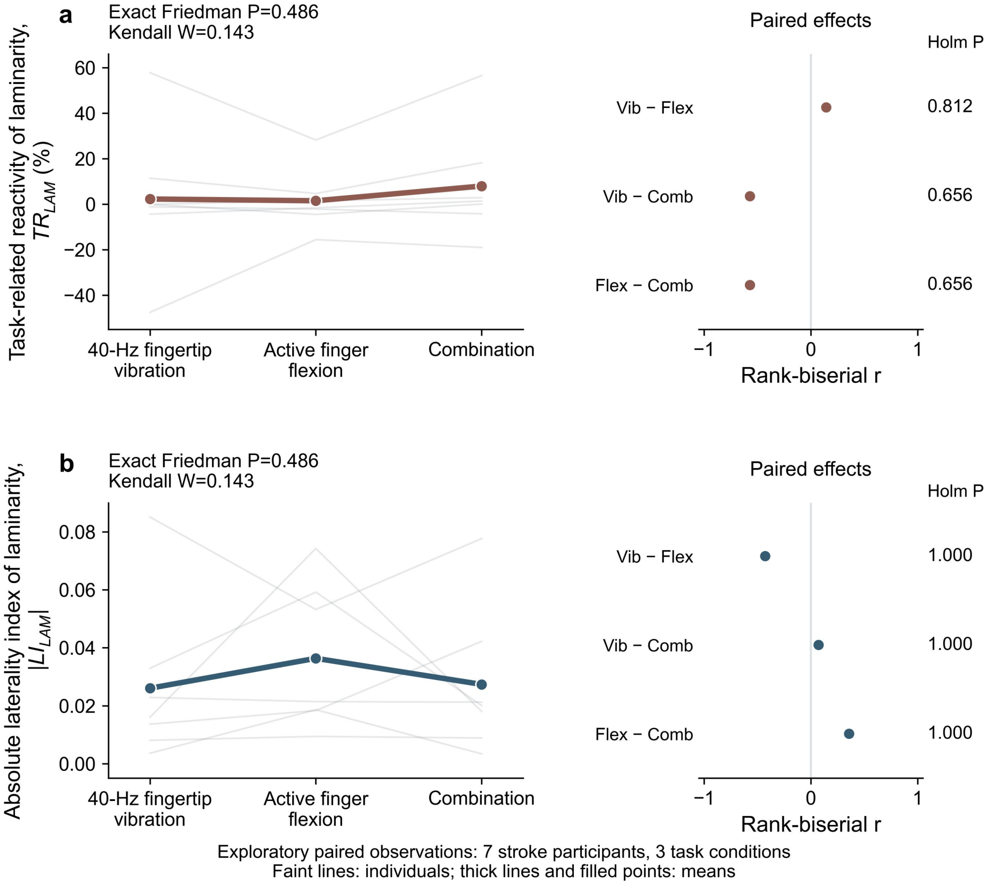


**Supplementary Fig. 9 Paired observations across three conditions show individual variation in response direction and magnitude**

Seven patients completed three conditions (21 participant–condition records). **a**, $TR_{LAM}$. **b**, $|LI_{LAM}|$. Faint lines connect individuals; thick lines/filled points show arithmetic means. $TR_{LAM}$ uses each participant’s separate Rest recording. Right-hand points show paired rank-biserial effects (first minus second condition), with Holm-adjusted $P$ values[14]. Both features yielded exact Friedman $Q = 2$, $P = 0.4861325$, Kendall’s $W = 0.142857$. Exact two-sided paired Wilcoxon signed-rank contrasts formed separate three-comparison Holm families per feature: 0.8125/0.65625/0.65625 in a and all 1.000 in **b**. No error bars are plotted. Vib, 40-Hz fingertip vibration; Flex, active finger flexion; Comb, combined condition; W, Kendall’s coefficient of concordance.

We compared clinical, demographic and onset-to-enrolment profiles to characterize the clinical context of the EEG groups (Supplementary Table 1). Median MBI scores were 85 in C1 (five participants) and 65 in C2 (45 participants), with the same permutation-$U$ result as Fig. 4c (unadjusted $P = 0.1182$). Corresponding NIHSS and mRS $P$ values were 0.8974 and 0.5263; age and onset-to-enrolment days yielded 0.5852 and 0.2758. None of these variables showed a significant between-cluster difference. The table also compares absolute laterality index of laminarity by paretic side and relates both core features to onset-to-enrolment days overall and within clusters, placing the EEG grouping in its clinical, lateral and temporal context.

**Supplementary Table 1 Clinical and demographic profiles of the EEG groups and related association analyses**

| Characteristic / Variable | Overall<br>($n = 50$) | Cluster 1<br>($n = 5$) | Cluster 2<br>($n = 45$) | Statistical test and value |
| --- | --- | --- | --- | --- |
| Age (years) | 57.5 [52, 63.75]<br>($n = 50$) | 60 [54, 68]<br>($n = 5$) | 57 [52, 63]<br>($n = 45$) | Permutation Mann–Whitney<br>$U = 130.5$<br>Unadjusted $P = 0.5852$ |
| Sex (male / female) | 39 / 11<br>($n = 50$) | 4 / 1<br>($n = 5$) | 35 / 10<br>($n = 45$) | Fisher exact (two-sided)<br>$P = 1.0000$ |
| Onset-to-enrollment interval (days) | 3 [2, 6]<br>($n = 50$) | 2 [2, 2]<br>($n = 5$) | 3 [2, 7]<br>($n = 45$) | Permutation Mann–Whitney<br>$U = 78$<br>Unadjusted $P = 0.2758$ |
| NIHSS score | 3 [2, 6]<br>($n = 50$) | 3 [3, 4]<br>($n = 5$) | 3 [2, 6]<br>($n = 45$) | Permutation Mann–Whitney<br>$U = 107.5$<br>Unadjusted $P = 0.8974$ |
| Modified Barthel Index (MBI) | 70 [55, 85]<br>($n = 50$) | 85 [81, 90]<br>($n = 5$) | 65 [55, 85]<br>($n = 45$) | Permutation Mann–Whitney<br>$U = 161$<br>Unadjusted $P = 0.1182$ |
| mRS score | 3 [1, 4]<br>($n = 50$) | 1 [1, 4]<br>($n = 5$) | 3 [1, 4]<br>($n = 45$) | Permutation Mann–Whitney<br>$U = 92$<br>Unadjusted $P = 0.5263$ |

| **Characteristic / Variable** | **Overall ($n$ = 50)** | **Cluster 1 ($n$ = 5)** | **Cluster 2 ($n$ = 45)** | **Statistical test and value** |
| --- | --- | --- | --- | --- |
| Paretic side counts and separate laterality analysis | L = 28; R = 22<br>($n$ = 50) | L = 2; R = 3<br>($n$ = 5) | L = 26; R = 19<br>($n$ = 45) | Welch t = -0.850<br>$P$ = 0.401; d = -0.254<br>L $n$ = 28; R $n$ = 22 |
| Time covariate screening ($TR_{LAM}$) | $\rho$ = 0.201<br>$P$ = 0.162<br>($n$ = 50) | $\rho$ = 0.707<br>$P$ = 0.400<br>($n$ = 5) | $\rho$ = 0.179<br>$P$ = 0.237<br>($n$ = 45) | Two-sided Spearman<br>Overall: asymptotic $P$<br>Clusters: permutation $P$ |
| Time covariate screening ($\left\lvert LI_{LAM}\right\rvert$) | $\rho$ = -0.129<br>$P$ = 0.374<br>($n$ = 50) | $\rho$ = -0.707<br>$P$ = 0.400<br>($n$ = 5) | $\rho$ = -0.054<br>$P$ = 0.721<br>($n$ = 45) | Two-sided Spearman<br>Overall: asymptotic $P$<br>Clusters: permutation $P$ |

Overall $n$ = 50; C1 $n$ = 5, C2 $n$ = 45. Continuous/ordinal variables are median [25th, 75th percentiles]; categorical variables are counts. Age, onset-to-enrolment days, NIHSS, MBI and mRS use two-sided permutation Mann–Whitney $U$ tests (100000 reallocations; C1 first), with exploratory unadjusted $P$ values for all five comparisons. Sex uses a two-sided Fisher exact test ($P$ = 1.000); paretic-side counts are descriptive. A separate Welch’s $t$ test compares $\left|LI_{LAM}\right|$ in all 28 patients with left-sided and 22 with right-sided paresis: $t$ = −0.850, $P$ = 0.40110, pooled-SD Cohen’s $d$ = −0.25353 (left minus right). Time-since-onset associations use two-sided Spearman tests: asymptotic overall, exact pairing permutations in C1 and randomized pairing permutations in C2 (Supplementary Methods 2). Cells report unadjusted $P$. Time denotes onset-to-enrolment days; L/R, left/right paresis.
